# CLIPer: Contrastive Learning for Disordered Linker Prediction and Discrimination from Other Disordered Regions

**DOI:** 10.64898/2026.12.02.770943

**Authors:** Jiahua Hu, Xinning Lu, Kui Wang

## Abstract

Disordered linkers (DLs) are intrinsically disordered regions that connect adjacent functional regions/domains, thereby contributing to key cellular functions such as allosteric regulation, phase separation, and DNA packaging. Accurate DL prediction is therefore biologically important and has attracted considerable research interest. However, owing to the limited amount of experimentally annotated data (only about 400 DLs are currently known), most existing DL predictors cannot accurately distinguish DL regions from other disordered regions. To address this issue, we developed a novel prediction model, CLIPer (Contrastive Learning for Intrinsically Disordered Protein Linker), which is based on the protein language model ProstT5 [6] and incorporates contrastive learning to discriminate DLs from other disordered regions. We designed two evaluation scenarios and compared our model with the best-performing DL predictors in CAID3 [13], the most recent Critical Assessment of Protein Intrinsic Disorder Prediction: (1) a typical scenario, predicting whether a residue belongs to a linker or non-linker region; and (2) a discrimination scenario, predicting whether a disordered residue belongs to a DL or another type of disordered region. The results demonstrate that our model outperforms other methods across both scenarios, indicating that CLIPer can not only accurately predict DLs but also distinguish them from other disordered regions. CLIPer is freely available at https://github.com/hjhuiuaa/CLIPer.

## 1 Introduction

Disordered linkers (DLs), a subclass of intrinsically disordered protein regions, are tightly implicated in multi-subunit assembly, receptor binding, intermolecular interactions, protein folding, and post-translational modifications [15,18]. Owing to these versatile functional roles, DLs have found widespread applications in drug and antibody design, molecular dynamics studies of protein folding, as well as phylogenetic and evolutionary analyses of homologous proteins.

Unlike canonical protein secondary structures (*α*-helices, *β*-sheets, etc.) or conserved structural motifs (e.g., zinc fingers in DNA polymerases), DLs lack stereotyped sequence or structural signatures. Consequently, identifying DL segments and distinguishing them from other residues—particularly other intrinsically disordered regions—remains a substantial challenge. In recent years, protein language models (pLMs) have emerged and demonstrated strong performance across a spectrum of downstream tasks, including sequence-to-structure prediction and residue-level classification. This progress has spurred the development of numerous pLM-based predictors tailored for DL identification. These predictors are evaluated in the Critical Assessment of protein Intrinsic Disorder (CAID), a community-wide blind competition that evaluates disorder-prediction methods against held-out DisProt annotations [16,4]. CAID2 marked the first CAID round featuring a dedicated linker track. Wang et al. later re-evaluated the CAID2 linker predictions and demonstrated that the official evaluation protocol imposes a simpler setting than the biologically relevant task [20]. The linker benchmark set comprised 40 proteins with experimentally validated linkers; for 45% of these proteins, linker residues constituted the sole disordered segments. Under the official protocol, all non-linker residues are treated as negatives. As a result, predictors that merely separate ordered from disordered residues can achieve deceptively high scores without learning to discriminate linkers from other disordered regions. When predictions were re-evaluated using other disordered residues as negatives instead, intrinsically disordered region (IDR) predictors degraded to near-random performance. We use this harder comparison as Scene 2.

Although pre-trained pLMs are learned on massive datasets of general protein sequences and structures, they are inherently biased toward separating ordered regions from disordered regions rather than prioritizing linker-specific discrimination. Combined with the scarcity of experimentally verified DL sequences, straightforward pLM-based pipelines yield unsatisfactory performance in Scene 2, especially when both target linkers and negative samples reside within disordered segments. To remedy this limitation, we integrate contrastive learning into our pLM-based predictor, enabling the model to retrieve true positives (DLs) from confounding hard negatives (disordered non-linker regions).

We propose CLIPer (Contrastive Learning for Intrinsically Disordered Protein Linker), a new DL predictor powered by ProstT5 featuring contrastive learning. We evaluate it in Scene 1, which asks whether a residue belongs to a linker or a non-linker region, and in Scene 2, which asks whether a disordered residue belongs to a DL or another type of disordered region. CLIPer achieves state-of-the-art performance in both scenes among publicly accessible predictors on the CAID3 leaderboard.

## 2 Related Works

### 2.1 Disordered Linker Predictor

Computational methods for identifying disordered linkers have evolved from shallow models built on handcrafted sequence profiles to deep architectures driven by protein language models and predicted structures. An early dedicated tool, DFLpred [15], uses a local sliding window of sequence-derived propensities and a logistic regression classifier to enable fast proteome-scale screening, at the cost of modest predictive accuracy. To improve accuracy, APOD [18] integrates local window features with protein-level disorder content, evolutionary conservation from PSI-BLAST [1], and putative structural properties from SPARKS-X [21] and DISOPRED3 [7] into a support vector machine. Although APOD substantially outperforms DFLpred, its reliance on multiple alignment and profile-generation pipelines makes inference computationally expensive.

More recent methods submitted to CAID2 [4] and CAID3 [13] replace manual feature engineering with pretrained representations or structure-derived inputs. DisoFLAG [17] extracts residue embeddings from ProtT5 [5], captures sequence context with a bidirectional GRU, and models correlations among disorder and six disorder-related functions—including flexible linkers—through a graph convolutional network. The LINKER-Pred family [14] combines ProtTrans [5] and MSA-Transformer [19] embeddings in an ensemble of shallow convolutional networks trained on DisProt linkers and domain-linker-domain structures, while IPA-AF2-Linker [12] predicts linkers from AlphaFold2 [8] pLDDT and relative solvent accessibility profiles.

Despite strong gains on the standard CAID linker benchmark, existing evaluations expose a critical limitation in how these predictors handle disordered non-linker regions. In the standard benchmark, where all non-linker residues— both ordered and disordered non-linker—serve as negatives, a strong disorder signal is sufficient to achieve a high area under the ROC curve (AUC). In CAID3, for instance, the IDR predictor DisoFLAG-IDR achieved a higher AUC on the linker reference set than the linker-specific predictor DisoFLAG-DFL (0.866 vs. 0.846), yet a substantially lower average precision score (0.312 vs. 0.392) [13]. A dedicated reassessment of CAID2 linker predictions across three evaluation settings further showed that when negatives are restricted to other disordered residues (hard negatives), IDR predictors perform near random and even the best dedicated predictor, APOD, reaches an AUC of only ∼0.72 at the residue level and ∼0.66 when identifying linker-harboring proteins [20]. Thus, separating disordered linkers from other intrinsically disordered regions remains an unresolved challenge.

### 2.2 Protein Language Model (pLM)

Recently, Protein language models (pLMs) trained on hundreds of millions of sequences have been increasingly favored for sequence prediction. Models such as ProtT5 [5] and ESM-2 [11] can deduce evolutionary and biophysical information directly from sequences. In CAID3, 14 of the 24 newly evaluated predictors incorporated pLM embeddings, with most of the leading methods featuring pLM backbones across the benchmark [13].

However, most pLM-based disorder predictors were built on sequence-only models such as ProtT5 or ESM-2. Because disordered linkers are defined not merely by local sequence disorder but by their structural role in tethering adjacent folded domains or structural elements, purely sequence-pretrained embeddings offer limited cues for distinguishing linkers from terminal or non-linking disordered segments. ProstT5 [6] addresses this modality gap via continuing the pre-training of ProtT5 on a bilingual translation objective between 1D amino acid sequences and 3D structural states encoded with the Foldseek 3Di alphabet [9]. As a result, ProstT5 embeddings inject structural context into single-sequence representations without 3D coordinates or multi-sequence alignments at test time. Even with structure-informed embeddings available, standard supervised learning remains dominated by the abundant ordered residues in the negative class, leaving the boundary between linkers and other disordered regions weakly defined.

### 2.3 Contrastive Learning

Contrastive learning pulls together samples that share a label and pushes apart samples that do not [3]. Supervised contrastive learning extends this objective to labeled residues, attracting residues of the same class and repelling residues of different classes [10].

This objective fits disordered-linker prediction because experimentally validated linkers in DisProt [2] number only a few hundred regions, and the non-linker residues in a training set mix a large majority of easy negatives (ordered residues) with a small set of hard negatives (disordered non-linker residues). Using binary cross-entropy alone, a predictor can achieve low training loss primarily by separating ordered residues from disordered residues, and it then misclassifies disordered non-linker regions as false positives. Contrastive learning instead compares disordered residues with ordered residues, and disordered linkers with disordered non-linkers, so that these hard negatives are separated before the final classification.

In our work, we combine ProstT5 representations with residue-level supervised contrastive learning in CLIPer to explicitly separate linker residues from both ordered residues and disordered non-linker residues before final classification.

## 3 Data and Methods

### 3.1 Data

To enable a fair comparison with the predictors from CAID3, we constructed our training datasets using DisProt data available prior to CAID3 (https://disprot.org/; December 2023). We retrieved regions functionally annotated as disorder linkers in DisProt using the IDP ontology term IDPO:00502, yielding a total of 280 sequences and 12,399 residues annotated as disorder linker residues. We also randomly selected 280 additional sequences from DisProt at a 1:1 ratio as supplementary negative samples, as these sequences contain disordered non-linker regions. The 560 sequences were then randomly split into 448 sequences for training and 112 sequences for validation (8:2). The training set contained 9,812 disorder-linker residues, 33,776 disordered non-linker residues, and 241,029 ordered residues, whereas the validation set contained 2,587 disorder-linker residues, 8,560 disordered non-linker residues, and 64,548 ordered residues.

All test data were derived from CAID3 (https://caid.idpcentral.org/challenge/results). For Scene 1, we used all 31 sequences annotated with disorder linkers in CAID3, comprising 1,379 disorder-linker residues, 1,002 disordered non-linker residues, and 18,117 ordered residues; the latter two categories served as negative samples in Scene 1. To examine the ability of the predictors to distinguish disorder from disorder linkers, we designed Scene 2. In addition to retaining the disorder-linker sequences from Scene 1, we randomly selected 31 sequences without linkers from the Disorder-PDB dataset at a 1:1 ratio. In total, the test dataset in Scene 2 includes 1,379 disorder-linker residues as positive samples and 3,983 disordered non-linker residues as negative samples.

### 3.2 Protein Sequence Profile

We use a protein language model to extract sequence features. ProstT5 is a Transformer-based protein language model. Compared with ESM-2, it is faster and its predictions are more accurate, so we chose ProstT5 to extract features. ProstT5 has been further pre-trained with structural information, and we use the resulting embeddings as residue features.

Because the maximum input length of ProstT5 is 1,024, sequences longer than 1,024 residues must be preprocessed. We split each sequence into segments of length 1,024, pass them through the model, and concatenate the output feature vectors in residue order. We tried several preprocessing schemes. Taking both predictive accuracy and the time required to extract features into account, we adopted this relatively simple procedure.

ProstT5 outputs a 1,024-dimensional vector for each residue. To reflect the influence of neighboring residues, each residue is represented by a 3,072-dimensional vector, formed by concatenating, in order, the 1,024-dimensional features of the residue on the left, the 1,024-dimensional features of the residue itself, and the 1,024-dimensional features of the residue on the right. For residues at either end of the sequence, the missing left or right side is filled with 1,024 zeros. This design makes the boundaries of linker regions and disordered regions clearer and is better suited to region-level prediction.

### 3.3 Design and Training of CLIPer

#### Network Architecture

The backbone is a convolutional layer followed by one bidirectional GRU.

The 3,072-dimensional features first pass through dropout with rate 0.2 and then enter the convolutional layer (Fig. 1). The convolution uses kernel size *k* = 3 and padding *p* = 1, and it outputs 128-dimensional vectors. A ReLU follows the convolution. After two dropout layers with rate 0.5, the features enter the bidirectional GRU. Because a linker usually occurs as a contiguous linker region, we use a bidirectional recurrent layer to capture this run of consecutive positive residues. The forward and backward GRUs each output 64-dimensional features, which are concatenated into a 128-dimensional vector. LayerNorm normalizes this vector. One further dropout with rate 0.5 then produces the vector *h*.

**Fig. 1:**
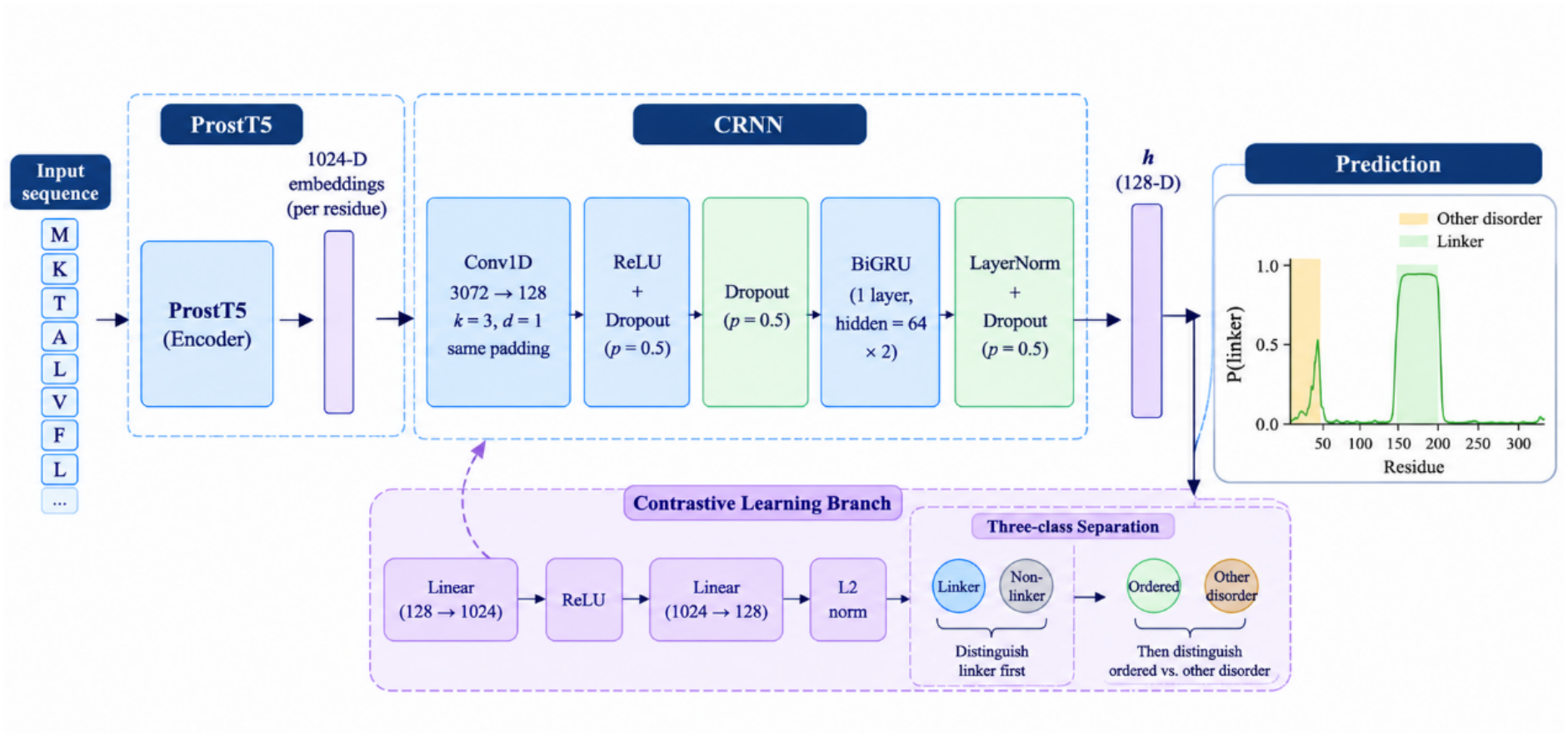
Schematic of the CLIPer architecture. Features are extracted from the sequence by a protein language model, passed through a convolutional layer and a bidirectional GRU layer (a CRNN), and finally output as a prediction curve. The model weights are obtained by jointly optimizing the cross-entropy loss and the supervised contrastive loss.

**Fig. 2:**
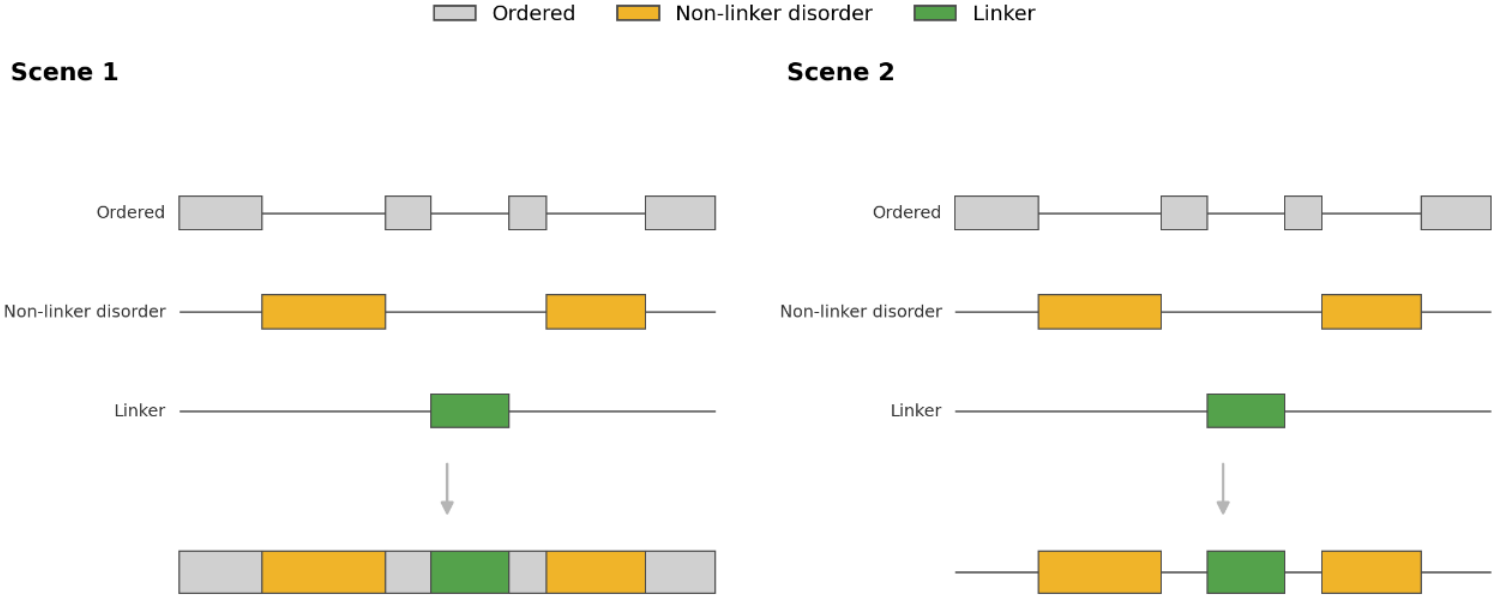
Division of residues in the two scenes. Scene 1 follows the CAID linker comparison: linker residues are positive and all other residues are negative. Scene 2 is restricted to disordered residues: linker residues are positive and disordered non-linker residues are negative.

The vector *h* is sent into two branches, a prediction branch and a contrastive branch, which correspond to the classification term and the contrastive term of the loss. In the prediction branch, a linear layer maps *h* to a one-dimensional output, and a sigmoid produces the prediction from which the cross-entropy classification loss is computed. In the contrastive branch, *h* is linearly transformed and normalized, and the supervised contrastive loss is computed.

#### Training Objectives

To predict linkers more accurately and to distinguish linkers from other disordered residues, we use three-class contrastive learning and add the contrastive loss to the objective. The loss consists of a classification term and a contrastive term,

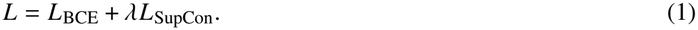

The contrastive term is a supervised contrastive loss. The original binary labels are replaced by three classes: ordered residues, disordered non-linker residues, and linkers. An anchor residue *i* is mapped to a normalized projection *z*_*i*_. Residues of the same class are pulled together in this projection space, and residues of different classes are pushed apart. *P*(*i*) is the set of other residues of the same class, and *A*(*i*) is the set of the other residues being contrasted. The supervised contrastive loss is

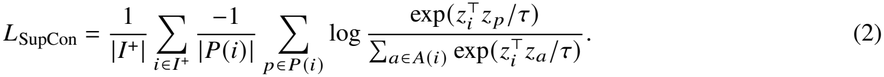

The closer a residue is to others of the same class, and the farther it is from residues of other classes, the smaller *L*_SupCon_ becomes.

The classification term uses binary cross-entropy. Because positive samples are a small fraction of the sample space, a positive-sample weight is applied to the linker term,

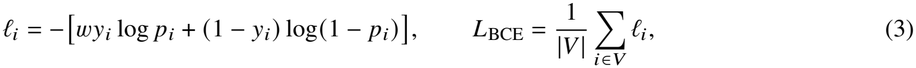

where *y*_*i*_ is the binary linker label, *p*_*i*_ is the predicted linker probability, and the positive weight is

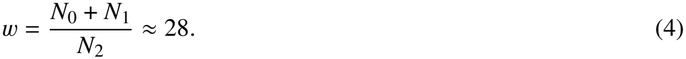

The hyperparameter *λ* is set to 0.2.

### 3.4 Training Setup

All experiments were conducted on two NVIDIA RTX A6000 GPUs, each with 48 GB of memory. We use AdamW as the optimizer. The learning rate is 2 × 10^−4^. During training, an improvement of 0.002 in Scene 1 AUC is the condition for accepting a new model iteration.

### 3.5 Evaluation Metrics

AUC, APS, and *F*_1 max_ are the metrics used in this evaluation and in the official CAID3 assessment:

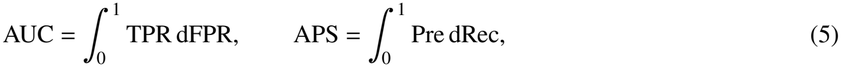

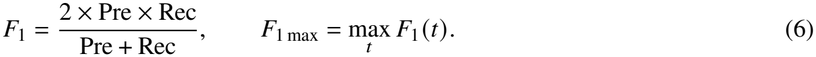

## 4 Results

To test CLIPer’s ability to predict linkers and to distinguish linkers from other disordered residues, we evaluate two scenes. The training and validation sets were constructed from DisProt entries available before CAID3, and the CAID3 linker sequences are used as the Scene 1 test set. We compare CLIPer with the ten highest-ranking methods on the CAID3 linker evaluation: IPA-AF2-Linker [12,8], LINKER-Pred2, LINKER-Pred [14], DisoFLAG-IDR [17], LINKER-Pred-Lite, DisorderUnetLM, DisoFLAG-DFL [17], APOD [18], flDPnn3a, and ESMDisPred-2PDB. Each method provides one residue-level score, which is evaluated with AUC, APS, and *F*_1max_. Table 1 reports the Scene 1 AUC, AUPRC, and *F*_1max_ of CLIPer on the training, validation, and test sets. AUPRC is the average precision score (APS) used in the comparisons below.

**Table 1:** Scene 1 AUC, AUPRC, and *F*_1 max_ of CLIPer on the training, validation, and test sets.

| Dataset | AUC | AUPRC | *F*<sub>1 max</sub> |
|---|---|---|---|
| Training | 0.943 | 0.367 | 0.418 |
| Validation | 0.907 | 0.294 | 0.351 |
| Test | 0.911 | 0.519 | 0.521 |

Scene 1 follows the CAID linker comparison: positive residues are linkers and negative residues are all other residues. For AUC (Fig. 3A), CLIPer reaches 0.911 and is the only compared model whose AUC exceeds 0.9. IPA-AF2-Linker is the closest to our method. IPA-AF2-Linker uses AlphaFold and obtains a high AUC, but predicting one sequence takes about 9.2 hours, which is a disadvantage. CLIPer leads every other method by at least 0.035. Many methods also fail to cover all 31 CAID3 sequences, whereas CLIPer can predict a sequence of any length and is more broadly applicable. For APS (Fig. 3C), IPA-AF2-Linker is only 0.045 below CLIPer, while all remaining methods trail by more than 0.11. At small recall, CLIPer keeps precision near 1.0, and it maintains a relatively higher precision as recall increases. For *F*_1max_ (Fig. 3E), CLIPer reaches its maximum at a threshold of 0.874 and is about 0.04 or more above the other models. In summary, CLIPer attains the highest AUC, APS, and *F*_1max_ among the methods compared in Scene 1.

**Fig. 3:**
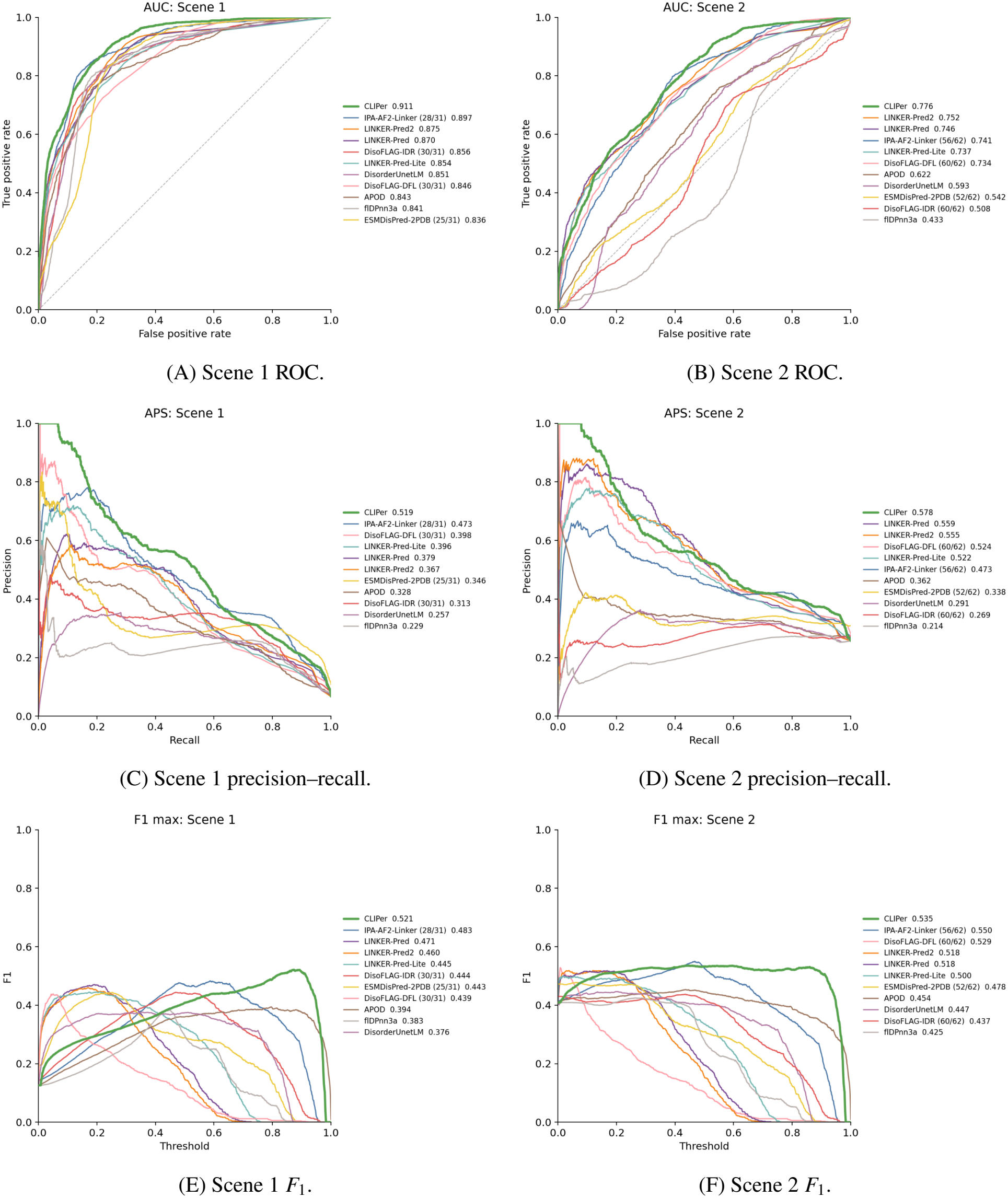
Comparison on the two scenes. The left column is Scene 1 and the right column is Scene 2. From top to bottom: ROC, precision–recall, and *F*_1_ versus threshold. Legend entries report AUC, average precision, or *F*_1 max_. Parentheses give sequence coverage.

Scene 2 is restricted to disordered residues. Positive residues are linkers and negative residues are disordered non-linker residues, so the comparison measures the separation of linkers from other disordered residues. In addition to the disorder-linker sequences from Scene 1, Scene 2 includes 31 sequences without linkers from the Disorder-PDB dataset. The same ten methods are compared, because each method assigns one score to every residue it predicts. Separation of linkers from other disordered residues is more difficult than separation from ordered residues, and the AUC values are correspondingly lower. For AUC (Fig. 3B), CLIPer remains about 0.025 above the second-best method. Several of the stronger methods in Scene 1 are disorder predictors. In Scene 2, the five highest-ranking methods are linker predictors, indicating that this scene measures linker discrimination within disordered regions. For APS (Fig. 3D), CLIPer maintains precision close to 1.0 at low recall, and its APS exceeds that of the other methods. For *F*_1max_ (Fig. 3F), IPA-AF2-Linker attains a higher maximum than CLIPer, while CLIPer remains higher across most of the threshold range. Overall, CLIPer obtains the highest AUC and APS in Scene 2.

## 4.1 Empirical Verification

We illustrate the residue-level scores on DP04392 (Fig. 4), comparing CLIPer with IPA-AF2-Linker, the strongest method on the CAID3 linker evaluation, and ESMDisPred-2PDB, the strongest method on Disorder-NOX. The comparison focuses on whether a high score is assigned to the linker and a lower score to the other disordered segments. CLIPer assigns a high score to the linker and lower scores to the remaining disordered segments. IPA-AF2-Linker also assigns a high score to the linker, while the separation from the other disordered segments is less distinct. ESMDisPred-2PDB assigns high scores across disordered segments, including those that are not linkers.

**Fig. 4:**
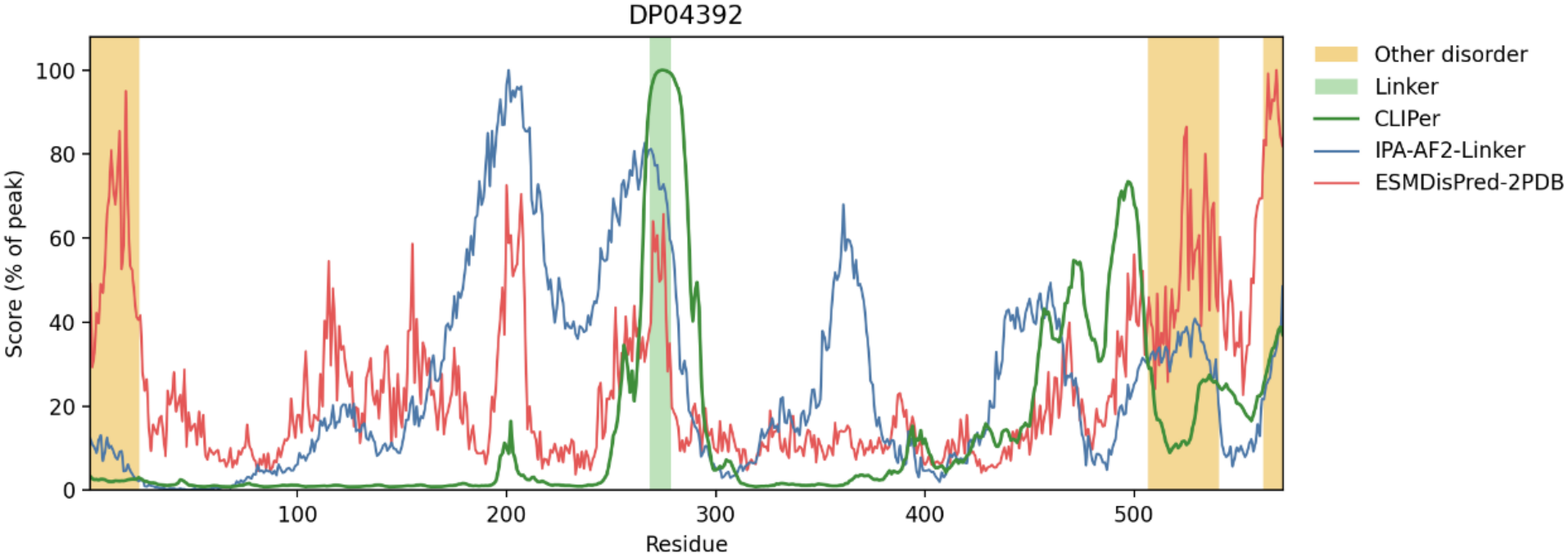
Per-residue scores on DP04392, the E3 ubiquitin-protein ligase IpaH3 of *Shigella flexneri* (571 residues). Residues 269–278 are the linker; other disordered segments are 1–24, 507–540, and 562–571. Each curve is scaled by its own maximum. IPA-AF2-Linker is the strongest CAID3 linker method shown here, and ESMDisPred-2PDB is the strongest Disorder-NOX method.

To illustrate CLIPer’s ability to distinguish linkers from other disordered residues, we computed the score distribution of CLIPer on the Scene 2 test set (Fig. 5A). Linkers are concentrated at high scores, with a mean of 0.749 and a median of 0.895. Other disordered residues are distributed at low scores, with a mean of 0.423 and a median of 0.378. The result shows that CLIPer separates linkers from other disordered residues effectively in Scene 2.

**Fig. 5:**
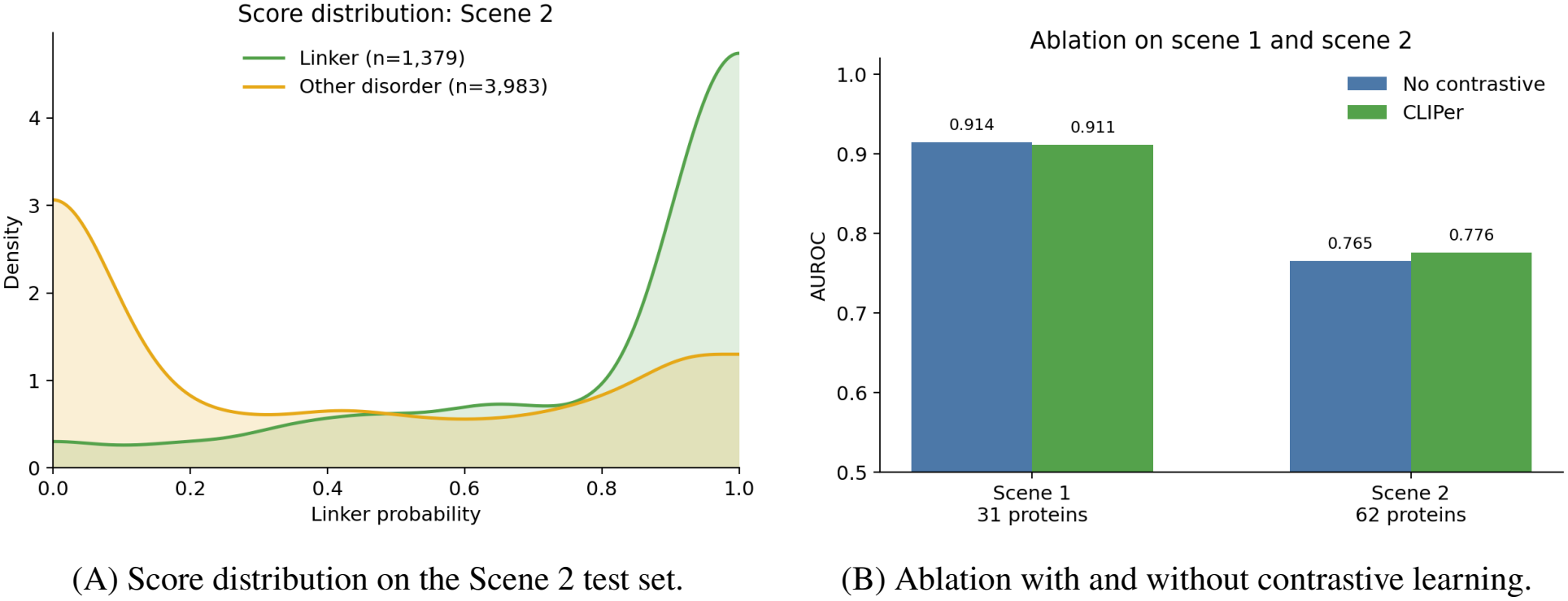
Score separation in Scene 2 and the effect of contrastive learning.

### 4.2 Ablation Studies

To show the advantage of contrastive learning in Scene 2, we ran an ablation of CLIPer with and without contrastive learning in both scenes (Fig. 5B). The results in the figure show that contrastive learning does not improve AUC in Scene 1, but it brings a substantial improvement in Scene 2. This indicates that contrastive learning serves to distinguish linkers from other disordered residues.

## 5 Conclusion

We present CLIPer, a contrastive-learning-based predictor for intrinsically disordered linkers. Experiments on the CAID3 dataset show that our model achieves state-of-the-art performance in both prediction accuracy and inference efficiency, outperforming existing methods. Built upon residue-level features constructed from ProstT5 input embeddings, CLIPer exhibits enhanced discriminative capacity for the latent signatures of disordered linkers, making it a practical tool for relevant prediction tasks. CLIPer consistently outperforms competing approaches in distinguishing disordered linkers from disordered non-linker regions in both scenes.

In future works, we envision transferring this contrastive learning paradigm to other prediction tasks, such as the identification of specialized functional domains. We also plan to explore more direct strategies for leveraging calibrated and predicted protein structural information to further improve the model’s discriminative power.

